# HPLC-DAD Polyphenolic Profiling, Antioxidant, Anti-Inflammatory, and Analgesic Activities of *Praxelis clematidea* Ethanolic Extract with Molecular Docking and ADMET Evaluation

**DOI:** 10.64898/2026.12.17.774938

**Authors:** Tanbin Jahan Ferdousy, Md Mehedy Hasan Miraz, Mohammad Abbas Gani, Mohammad Salahuddin Bhuiya, K M Khairul Alam

**Affiliations:** School of Pharmacy, BRAC University, Dhaka 1212, Bangladesh; Department of Pharmacy, Jahangirnagar University, Savar, Dhaka 1342, Bangladesh

**Keywords:** *Praxelis clematidea*, HPLC-DAD, Polyphenols, Antioxidant activity, Anti-inflammatory, Analgesic, Molecular docking, ADMET

## Abstract

*Praxelis clematidea* (Asteraceae) is used traditionally for managing metabolic, inflammatory, and painful disorders, yet its polyphenolic composition and underlying molecular mechanisms remain poorly characterized. This study aimed to quantify the major polyphenolic constituents of the ethanolic extract of *P. clematidea*, evaluate its antioxidant, anti-inflammatory, and analgesic activities, and investigate the molecular interactions and pharmacokinetic profiles of its identified phytochemicals through *in silico* modeling. Plant material was collected in Dhaka, Bangladesh, and was extracted via cold maceration with 95% ethanol. The extract was analyzed by HPLC-DAD against 16 phenolic standards. Of the 4 polyphenols present in the extract at the highest levels (151.15 mg/100 g), trans-ferulic acid was the most abundant at 77.35 ± 1.06 mg/100 g, followed by quercetin (35.27 ± 0.77 mg/100 g), kaempferol (32.52 ± 0.27 mg/100 g), and rosmarinic acid (6.01 ± 0.15 mg/100 g). Molecular docking of these compounds was conducted against human glutathione reductase (1XAN), TNF-α (2AZ5), COX-2 (3LN1), CB2 (6PT0), μ-opioid (5C1M), and δ-opioid (6PT3) receptors. ADME and toxicity properties of the were also predicted for the top-scoring compounds. In docking studies, rosmarinic acid (-6.1 kcal/mol) bound to glutathione reductase (1XAN) nearly as strongly as the standard (-6.2 kcal/mol). Rosmarinic acid (-6.2 kcal/mol) and quercetin (-5.6 kcal/mol) bound to TNF-α (2AZ5) with equal or greater affinity than SPD304 (-5.6 kcal/mol), but none of the compounds tested bound to the other proteins studied to the same extent as their respective inhibitors. Rosmarinic acid and quercetin had Lipinski compliant properties and good (0.55 and 0.56, respectively) bioavailability scores, as predicted by SwissADME, and would not cross the blood-brain barrier. Of the two, rosmarinic acid had the better safety profile, according to ProTox 3.0. Thus, it may be worth further investigation as a multi-target lead, along with quercetin. These results suggest that components of *P. clematidea*, in particular rosmarinic acid and quercetin, warrant further investigation as potential multi-target agents to treat conditions associated with oxidative stress, inflammation and pain.

## Introduction

Oxidative stress, inflammation, and pain are interrelated processes involved in many diseases, including rheumatoid arthritis, metabolic syndrome, and various cardiovascular and neurodegenerative diseases [1,2]. Under normal conditions, cells have mechanisms to remove reactive oxygen and nitrogen species to maintain an appropriate redox state. Some of these mechanisms include the enzymes glutathione reductase, superoxide dismutase, and catalase, and the tripeptide glutathione [3]. When the production of reactive species exceeds the cell’s ability to remove them, damage to cellular components, including lipids, proteins, and DNA, occurs [2,4]. Increased levels of reactive species also activate certain transcription factors, in particular NF-κB and various MAPKs, to induce expression of genes encoding pro-inflammatory cytokines and enzymes, including TNF-α, IL-1β, IL-6, COX-2, and iNOS [5,6].

Inflammation increases and prolongs nociception, ultimately causing chronic pain and increased sensitivity to noxious stimuli (hyperalgesia) [7]. Various substances produced and released at the site of tissue injury, including prostaglandin E2 (PGE2) produced by cyclooxygenase-2 (COX-2), bradykinin, histamine, and tumor necrosis factor-alpha (TNF-α), lower the threshold for activation of nociceptors, and cause peripheral sensitization [7,8]. Prolonged nociceptive input to the spinal cord leads to central sensitization and an increase in the perception of pain [8]. Some endogenous substances act to inhibit pain transmission and inflammation. These include opioids and cannabinoids acting on μ and δ opioid receptors, and on cannabinoid receptor 2 (CB2) receptors, located both peripherally and in the central nervous system [9,10]. Strategies to inhibit production of, and reduce levels of, pro-inflammatory mediators, and to modulate activity of nociceptive receptors, would no doubt be of value in treatment of many types of inflammatory pain.

Currently, most treatments to reduce inflammation and pain use nonsteroidal anti-inflammatory drugs (NSAIDs), glucocorticoids and opioids [11–13]. While these drugs relieve some of the symptoms, long term use is often limited by serious side effects. Non-selective NSAIDs can cause ulceration and damage to the lining of the stomach and kidneys [12]. Increased risk of cardiovascular events has also been associated with use of selective COX-2 inhibitors. Prolonged use of opioids can lead to respiratory depression, nausea, vomiting, sedation, constipation, tolerance and dependence [14]. Because of these and other adverse effects, safer alternative therapies are being sought to modulate the various pathways involved in inflammation and pain [15,16].

Of the many classes of compounds found in plants, polyphenols, including the hydroxycinnamic acids, flavan-3-ols, and flavonols, show the greatest promise as leads in drug discovery [17,18]. Polyphenols scavenge free radicals by donating a hydrogen atom or an electron to the radical [17]. They also increase the activity of some antioxidant enzymes. In addition to scavenging free radicals, some well-known polyphenols found in the diet and used medicinally, including ferulic acid, rosmarinic acid, quercetin, and kaempferol, inhibit expression of COX-2 and TNF-α, and suppress activation of NF-κB [18,19]. Since extracts of plants typically contain many of these compounds, which may act in concert to produce a particular effect, it is necessary to identify the components of an extract responsible for that effect [20].

*Praxelis clematidea* (Griseb.) R.M. King & H. Rob. (*Asteraceae*) is known as praetoria weed. It is native to South America and has spread to many parts of Asia, including Bangladesh [21,22]. Many plants in the *Asteraceae* have been used traditionally to treat various conditions, including inflammation, pain, wounds, and fever [23]. In Bangladesh, *P. clematidea* is used by some to lower elevated blood glucose, as well as to treat other conditions characterized by inflammation and pain. Previously, some constituents of other species of *Praxelis*, and of some other genera in the tribe *Eupatorieae*, have been identified, including flavonoids, phenolic acids, terpenoids, and components of essential oils [24,25]. Very little work has been done to identify and quantify the polyphenolic constituents of *P. clematidea*, or to assess any of its other potentially useful properties.

Incorporation of various scientific disciplines is now commonplace in ethnopharmacology to assess and explain the activity of traditional medicines [26]. Of these, HPLC with diode array detection (HPLC-DAD) is a useful technique for separation, identification, and quantification of many phenolic compounds in plant extracts [27]. Structure-based molecular docking and predictions of a compound’s absorption, distribution, metabolism, and excretion (ADMET) properties can also be quickly and easily done in silico to assess a compound’s potential to interact with and be suitable for modulation of various biological targets [28,29]. Using these techniques, the goal of the present study was to quantify some of the polyphenolic constituents of an ethanolic extract of *P. clematidea* by HPLC-DAD, and to assess the extract’s antioxidant, anti-inflammatory and analgesic activity. Binding of the extract’s components to and other drug-like properties with respect to some targets implicated in these conditions (glutathione reductase, TNF-α, COX-2, CB2, and μ- and δ-opioid receptors) were also investigated.

## Materials and methods

### Plant collection and authentication

*Praxelis clematidea* was chosen for this project based on information in the ethnobotanical literature and from interviews with traditional healers in Bangladesh, regarding the plant’s use in medicine. Of particular interest was the plant’s reputed ability to lower blood sugar. Specimens were collected in Birulia, Savar, Dhaka (23.8587° N, 90.3213° E), and assigned collection number 10263. Mr. Md. Abdur Rahim, Principal Experimental Officer, Department of Botany, Jahangirnagar University, identified the plant. A voucher specimen was prepared and deposited in the departmental herbarium.

### Processing of plant material

The plant material was first washed with distilled water to remove dirt, etc., from the surface. It was then dried in the sun for a week. The dried material was ground to a powder with a mill and stored in sealed containers, out of the light, at room temperature. In all, 2 kg of powdered plant material was extracted with 95% ethanol by cold maceration for 7 days, with stirring, for 3 extractions. Extractions were done in a Biobase fume hood to minimize loss of solvent.

### Filtration, concentration, and storage

After maceration the extract was filtered in stages through markin cloth, then cotton, and lastly Whatman #1 filter paper (125 mm, Whatman International Ltd.). The filtrates were combined and concentrated on rotary evaporators (DLAB RE100-Pro and Heidolph) at 40°C and 100 rpm. A vacuum pump and chiller set at 7°C were used to aid in removal of the solvent. Removal of solvent in this manner resulted in 87.38 g of concentrated ethanolic extract. The extract was placed in sterile petri dishes and stored at 2–8°C until further analysis.

### HPLC-DAD analysis of the phytoconstituents

HPLC with a diode array detector was used to determine the polyphenols in an extract of *P. clematidea*, essentially as described by Ahmed et al. (2021) [30]. Some changes were made to that method. Sixteen phenolic compounds were used as standards to prepare calibration curves. These were obtained from Sigma–Aldrich (St. Louis, MO): gallic acid, 3,4-dihydroxybenzoic acid, catechin hydrate, catechol, (−)-epicatechin, caffeic acid, vanillic acid, syringic acid, rutin hydrate, p-coumaric acid, trans-ferulic acid, rosmarinic acid, myricetin, quercetin, trans-cinnamic acid, and kaempferol. HPLC grade solvents methanol, acetonitrile, acetic acid and ethanol were purchased from Merck (Darmstadt, Germany). Stock solutions of the standards were made up in methanol in 25 mL volumetric flasks at the following concentrations: catechin hydrate, 50 µg/mL; catechol, (–)-epicatechin and rosmarinic acid, 30 µg/mL each; gallic acid, 20 µg/mL; 3,4-dihydroxybenzoic acid, 15 µg/mL; caffeic acid, vanillic acid, syringic acid, rutin hydrate, p-coumaric acid, trans-ferulic acid and quercetin, 10 µg/mL each; myricetin and kaempferol, 8 µg/mL each; and trans-cinnamic acid, 4 µg/mL. Various volumes of these solutions were combined and diluted with methanol to make calibration standards, which were stored at 4°C, in the dark. An accurately weighed portion of the *P. clematidea* extract was dissolved in methanol to give a solution within the range of the calibration standards. This solution was filtered through a 0.45 µm filter before injection. Chromatography was carried out on a Shimadzu LC-20A system (Shimadzu, Kyoto, Japan) consisting of a binary pump (LC-20AT), autosampler (SIL-20A HT), column oven (CTO-20A) and diode array detector (SPD-M20A), controlled by LCsolution software. Separation was carried out on a Luna C18 column (4.6 x 250 mm, 5 µm, Phenomenex) at 33°C. Solvent A was 1% acetic acid in acetonitrile and solvent B was 1% acetic acid in water. Both solvents were filtered through a 0.45 µm Nylon 6,6 membrane filter and degassed before use. The mobile phase was prepared by mixing varying proportions of solvents A and B as follows: 0 to 20 min, 5 to 25% A; 20 to 30 min, 25 to 40% A; 30 to 35 min, 40 to 60% A; 35 to 40 min, 60 to 30% A; 40 to 45 min, 30 to 5% A; 45 to 50 min, 5% A. Flow rate was 0.5 mL/min and the injection volume was 20 µL. Detection was at 270 nm. Prior to analyzing samples, linearity, limits of detection (LOD), and limits of quantification (LOQ) of the method were determined over the concentration ranges to be used.

### *In silico* assessment

#### Selection and preparation of ligands

Phytoconstituents identified through HPLC analyses of *P. clematidea* were selected for molecular docking studies. The 3D conformers of these compounds were retrieved in SDF format from the PubChem database (https://pubchem.ncbi.nlm.nih.gov/) [31]. These molecular structures underwent geometry optimization and energy minimization using Open Babel 3.1.1 to prepare them for docking simulations [32].

#### Retrieval and preparation of target proteins

The three-dimensional structures of the targets were obtained from the RCSB Protein Data Bank (https://www.rcsb.org/) [33]. The selected proteins included , and tyrosine kinase insulin receptor (7TYJ). Protein structures were cleaned using PyMOL (v3.1.9) [34,35], where water molecules, co-crystallized ligands, and irrelevant heteroatoms were removed. Only active chains were retained. Further energy minimization of the cleaned structures was conducted using Swiss-PdbViewer (v4.1.0) [36], and the optimized proteins were saved in PDB format.

#### Molecular docking study

Docking was performed using PyRx (v0.8) [37], employing the AutoDock Vina Wizard algorithm. All ligand molecules, including controls, were energy-minimized using the Universal Force Field (UFF) with the conjugate gradient optimization method. The exhaustiveness was set to 8. Docking results were exported in 3D structure and CSV formats and molecular structures of the top-scored ligands were saved in PDB formats. The docked complexes were analyzed using BIOVIA Discovery Studio 2021 Client (Dassault Systèmes) to visualize interactions, bond distances, and non-covalent interaction types. Ligands with the highest binding affinities were selected for further pharmacokinetic and dynamic evaluation.

#### ADME and toxicity prediction

Top-performing ligands from the docking study were evaluated for pharmacokinetic and toxicity properties. Canonical SMILES of each compound were obtained from PubChem database [38]. SwissADME (https://www.swissadme.ch/) was used to predict absorption, distribution, metabolism, and excretion (ADME) characteristics [39]. Parameters such as topological polar surface area (TPSA), MLogP (lipophilicity), LogS (water solubility), bioavailability scores, BBB permeability, and P-glycoprotein interaction were assessed. Toxicity profiles, including LD₅₀ values and toxicity classes, were determined using the ProTox 3.0 server (https://tox.charite.de/protox3/) [40]. These results helped in screening compounds with favorable pharmacokinetic and safety profiles.

## Results

### Identification and quantification of polyphenolic compounds

The HPLC-DAD chromatographic analysis of the *P. clematidea* extract enabled the simultaneous screening of 16 standard phenolic acids and flavonoids at 270 nm. Compound identification was confirmed by comparing the retention times and UV absorption spectra of the sample peaks against those of authentic reference standards analyzed under identical chromatographic conditions.

Of the 16 targeted polyphenolic standards, four compounds were detected and quantified in the *P. clematidea* extract, comprising two hydroxycinnamic acid derivatives and two flavonols (Table 1). The remaining 12 reference compounds—including gallic acid, 3,4-dihydroxybenzoic acid, catechin hydrate, catechol, (−)-epicatechin, caffeic acid, vanillic acid, syringic acid, rutin hydrate, *p*-coumaric acid, myricetin, and *trans*-cinnamic acid—were below the detection limits of the method and recorded as not detected (ND).

**Table 1.** Content of selected polyphenolic compounds in *Praxelis clematidea* extract determined by HPLC-DAD.

| **No.** | **Compound** | **Class** | **Concentration<br>(mg/100 g dry extract)** |
|---|---|---|---|
| 1 | Gallic acid | Hydroxybenzoic acid | ND |
| 2 | 3,4-Dihydroxybenzoic acid | Hydroxybenzoic acid | ND |
| 3 | Catechin hydrate | Flavan-3-ol | ND |
| 4 | Catechol | Benzenediol | ND |
| 5 | (−)-Epicatechin | Flavan-3-ol | ND |
| 6 | Caffeic acid | Hydroxycinnamic acid | ND |
| 7 | Vanillic acid | Hydroxybenzoic acid | ND |
| 8 | Syringic acid | Hydroxybenzoic acid | ND |
| 9 | Rutin hydrate | Flavonol glycoside | ND |
| 10 | p-Coumaric acid | Hydroxycinnamic acid | ND |
| 11 | trans-Ferulic acid | Hydroxycinnamic acid | 77.35 ± 1.06 |
| 12 | Rosmarinic acid | Hydroxycinnamic acid ester | 6.01 ± 0.15 |
| 13 | Myricetin | Flavonol | ND |
| 14 | Quercetin | Flavonol | 35.27 ± 0.77 |
| 15 | trans-Cinnamic acid | Phenylpropanoid | ND |
| 16 | Kaempferol | Flavonol | 32.52 ± 0.27 |

ND = Not detected

The total quantified content of the identified phenolic compounds in the dry extract was 151.15 mg/100 g. Among the detected analytes, *trans*-ferulic acid was the predominant phenolic constituent, accounting for 51.17% of the total quantified phenolics at a concentration of 77.35 ± 1.06 mg/100 g dry extract. The two flavonol aglycones, quercetin and kaempferol, were the next most abundant compounds at 35.27 ± 0.77 mg/100 g (23.33%) and 32.52 ± 0.27 mg/100 g (21.52%), respectively. Rosmarinic acid was present as a minor phenolic acid component at 6.01 ± 0.15 mg/100 g (3.98%).

### *In silico* analysis molecular docking study

To investigate some of the possible mechanisms by which *P. clematidea* may exert its antioxidant, anti-inflammatory, and analgesic effects, four polyphenols identified by HPLC in this plant (trans-ferulic acid, quercetin, kaempferol, and rosmarinic acid) were docked to six proteins: human glutathione reductase (1XAN), tumor necrosis factor alpha (2AZ5), mu opioid receptor (5C1M), cannabinoid receptor 2 (6PT0), delta opioid receptor (6PT3), and cyclooxygenase 2 (3LN1). Binding energies of the phytoconstituents to each of these proteins are shown in Table 2. More detailed information on the interactions of some of the better binding phytoconstituents with the proteins is given in Tables 3 and 4 along with Fig 1 and 2.

**Fig 1.**
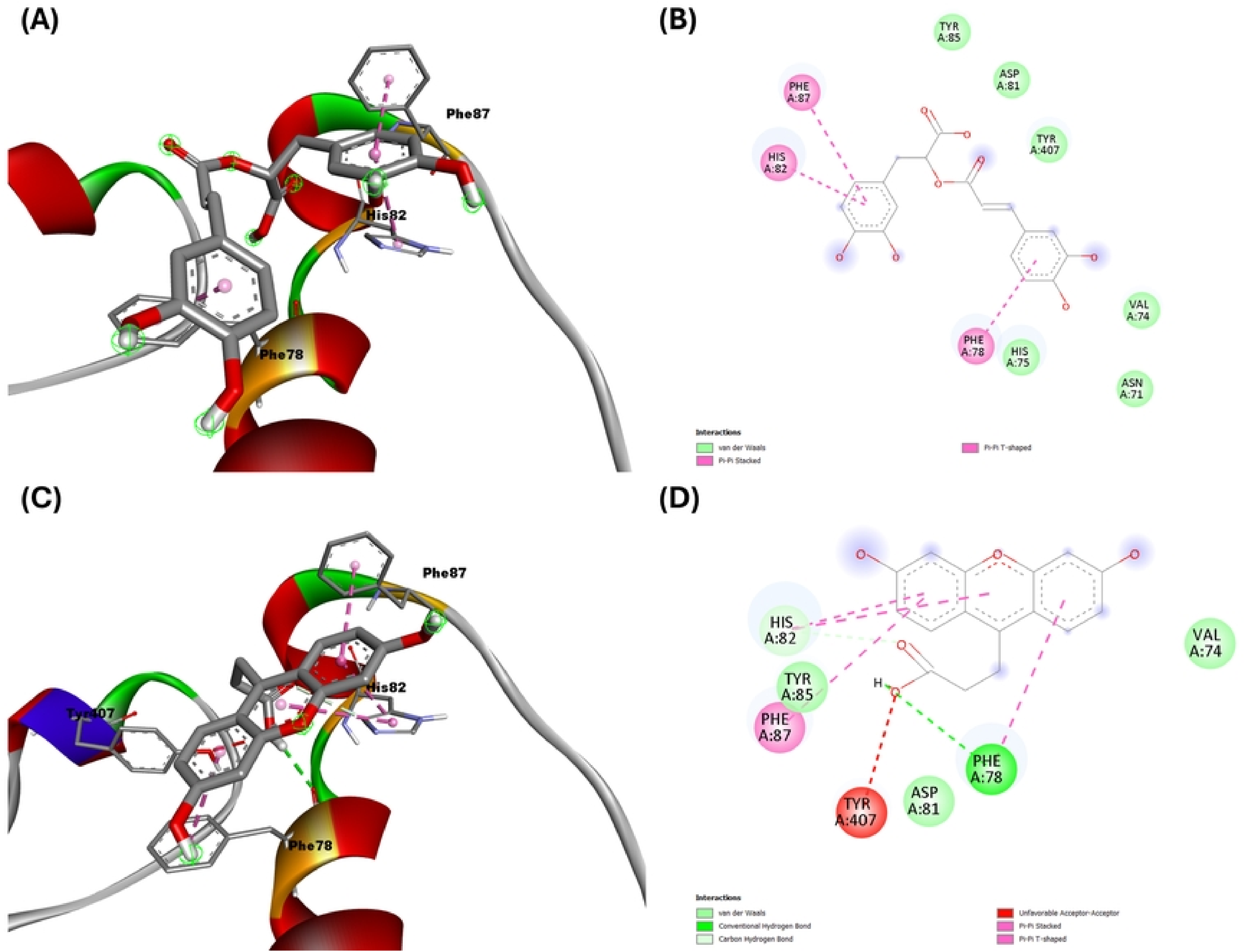
**Three-d**imensional (left) and two-dimensional (right) molecular docking interaction diagrams of (A, B) rosmarinic acid and (C, D) the co-crystallized xanthene derivative standard within the binding pocket of human glutathione reductase (PDB: 1XAN).

**Fig 2.**
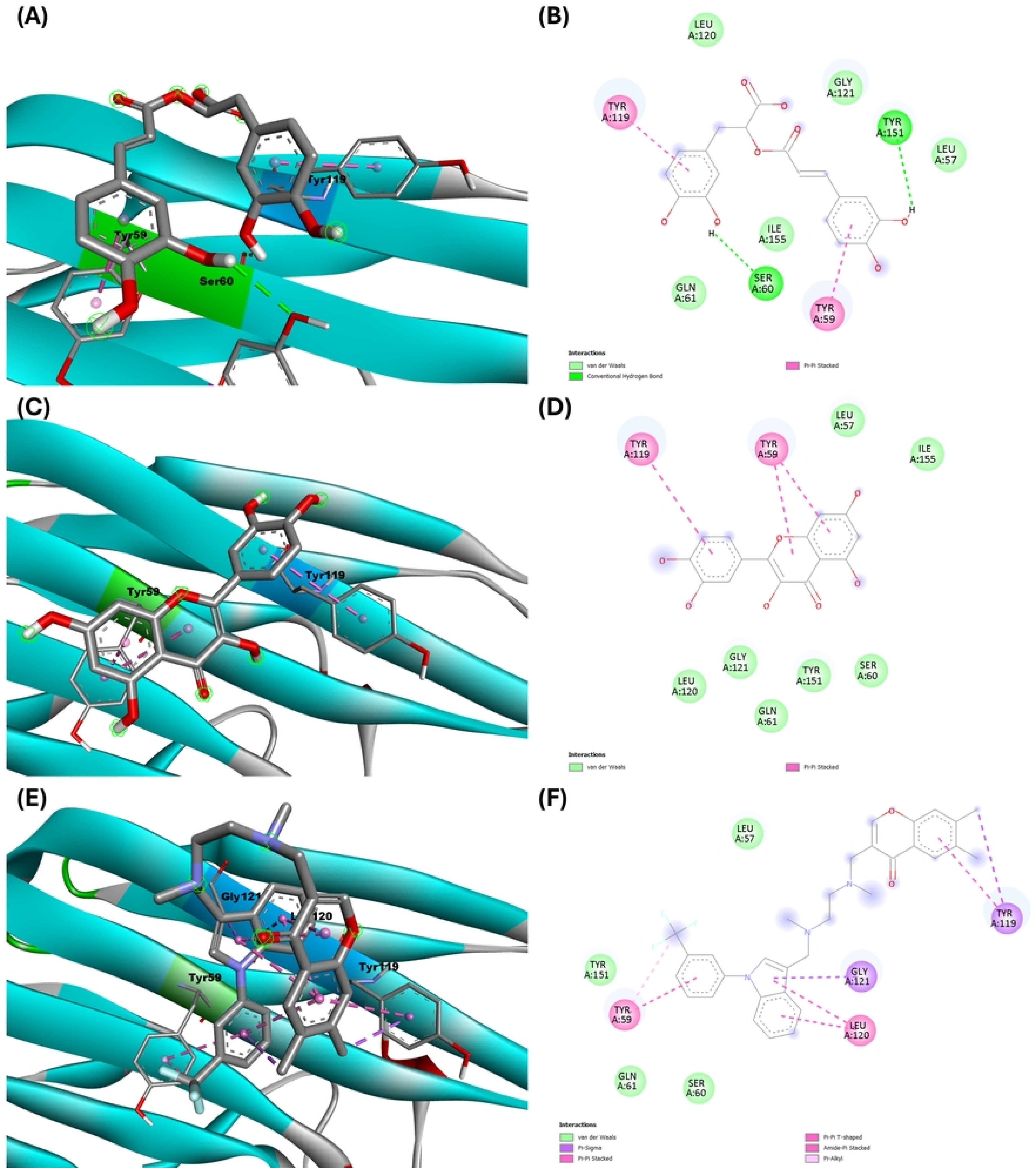
Three-dimensional (left) and two-dimensional (right) molecular docking interaction diagrams of (A, B) rosmarinic acid, (C, D) quercetin, and (E, F) the reference inhibitor SPD304 within the active site of tumor necrosis factor-alpha (TNF-α; PDB: 2AZ5).

**Table 2.** Molecular docking binding affinities (kcal/mol) of the major HPLC-identified polyphenolic constituents of *Praxelis clematidea* and reference standard ligands against target inflammatory and nociceptive receptors.

| **Ligand / Standard** | **Human glutathione reductase (PDB: 1XAN)** | **TNF-α (PDB: 2AZ5)** | **μ-Opioid receptor (PDB: 5C1M)** | **CB2 receptor (PDB: 6PT0)** | **δ-Opioid receptor (PDB: 6PT3)** | **COX-2 (PDB: 3LN1)** |
|---|---|---|---|---|---|---|
| trans-Ferulic acid | −4.8 | −4.9 | −6.1 | −7.1 | −6.6 | −7.4 |
| Quercetin | −5.7 | **−5.6** | −8.1 | −8.4 | −8.2 | −9.7 |
| Kaempferol | −5.6 | −5.3 | −8.1 | −8.6 | −7.9 | −9.5 |
| Rosmarinic acid | **−6.1** | **−6.2** | −8.2 | −8.5 | −8.0 | −9.0 |
| Xanthene derivative (Std) | −6.1 | — | — | — | — | — |
| SPD304 (Std) | — | −5.6 | — | — | — | — |
| BU72 (Std) | — | — | −12.0 | — | — | — |
| WIN 55,212-2 (Std) | — | — | — | −12.0 | — | — |
| DPI-287 (Std) | — | — | — | — | −9.5 | — |
| Celecoxib (Std) | — | — | — | — | — | −12.1 |

**Table 3.** Molecular interaction profile of rosmarinic acid and the reference xanthene derivative standard against human glutathione reductase (PDB: 1XAN).

| **Compound** | **Binding Affinity (kcal/mol)** | **Interacting Residues** | **Distance (Å)** | **Interaction Category** | **Interaction Type** |
|---|---|---|---|---|---|
| Rosmarinic acid | −6.1 | Phe78 | 4.37 | Hydrophobic | π–π Stacked |
|  |  | His82 | 4.01 | Hydrophobic | π–π Stacked |
|  |  | Phe87 | 4.97 | Hydrophobic | π–π T-shaped |
| Xanthene derivative (Std) | −6.2 | Phe78 | 2.55 | Hydrogen Bond | Conventional H-bond |
|  |  | His82 | 3.33 | Hydrogen Bond | Carbon H-bond |
|  |  | Phe78 | 4.35 | Hydrophobic | π–π Stacked |
|  |  | His82 | 4.08, 5.21 | Hydrophobic | π–π Stacked |
|  |  | Phe87 | 5.03 | Hydrophobic | π–π T-shaped |

**Table 4.** Molecular interaction profiles of top-scoring rosmarinic acid, quercetin, and the reference inhibitor SPD304 against tumor necrosis factor-alpha (TNF-α; PDB: 2AZ5).

| **Compound** | **Binding Affinity (kcal/mol)** | **Interacting Residues** | **Distance (Å)** | **Interaction Category** | **Interaction Type** |
|---|---|---|---|---|---|
| Rosmarinic acid | −6.2 | Tyr151 | 2.76 | Hydrogen Bond | Conventional H-bond |
|  |  | Ser60 | 2.83 | Hydrogen Bond | Conventional H-bond |
|  |  | Tyr59 | 3.77 | Hydrophobic | π–π Stacked |
|  |  | Tyr119 | 4.47 | Hydrophobic | π–π Stacked |
| Quercetin | −5.6 | Tyr59 | 4.14, 5.28 | Hydrophobic | π–π Stacked |
|  |  | Tyr119 | 5.33 | Hydrophobic | π–π Stacked |
| SPD304 (Std) | −5.6 | Gly121 | 3.64 | Hydrophobic | π–Sigma |
|  |  | Tyr119 | 3.98 | Hydrophobic | π–Sigma |
|  |  | Tyr59 | 4.76 | Hydrophobic | π–π Stacked |
|  |  | Tyr119 | 5.69 | Hydrophobic | π–π T-shaped |
|  |  | Leu120; Gly121 | 3.81, 4.29 | Hydrophobic | Amide–π Stacked |
|  |  | Tyr59 | 3.91 | Hydrophobic | π–Alkyl |

Of the phytoconstituents tested, binding to the various proteins ranged in energy from -4.8 to - 9.7 kcal/mol (Table 2). Quercetin had the greatest affinity of the phytoconstituents for cyclooxygenase 2 at -9.7 kcal/mol, followed by kaempferol at -9.5 kcal/mol, and rosmarinic acid at -9.0 kcal/mol. Celecoxib bound to this enzyme with an energy of -12.1 kcal/mol. Rosmarinic acid, quercetin, and kaempferol had appreciable binding affinities to the nociceptive receptors, ranging from -8.1 to -8.2 kcal/mol to the μ-opioid receptor (BU72, -12.0 kcal/mol), -8.4 to -8.6 kcal/mol to the CB2 receptor (WIN 55,212-2, -12.0 kcal/mol), and -7.9 to -8.2 kcal/mol to the δ-opioid receptor (DPI-287, -9.5 kcal/mol). Of these, rosmarinic acid had a binding affinity of -6.1 kcal/mol to glutathione reductase, very close to that of the xanthene derivative co-crystallized with the enzyme (-6.2 kcal/mol). Rosmarinic acid (-6.2 kcal/mol) and quercetin (-5.6 kcal/mol) also had equal to or greater affinity than the TNF-α inhibitor SPD304 (-5.6 kcal/mol) for this target. Post-docking analysis of human glutathione reductase (1XAN) Rosmarinic acid (-6.1 kcal/mol) binds in the same hydrophobic region of the enzyme as the xanthene standard (-6.2 kcal/mol). From this binding position, it is able to form π-π interactions with Phe78 (4.37 Å) and His82 (4.01 Å), and a π-π T-shaped interaction with Phe87 (4.97 Å) (Fig 1A, B; Table 3). Surrounding these interactions are numerous van der Waals contacts with Val74, His75, Asn71, Asp81, Tyr85, and Tyr407. The xanthene standard also interacts with the same three aromatic amino acids to form π-π stacked interactions with Phe78 (4.35 Å) and His82 (4.08 and 5.21 Å), and a π-π T-shaped interaction with Phe87 (5.03 Å) (Fig 1C, D; Table 3). In addition, this ligand forms a hydrogen bond with Phe78 (2.55 Å) and a carbon-hydrogen bond with His82 (3.33 Å). Rosmarinic acid (-6.2 kcal/mol) bound to TNF-α (2AZ5) more strongly than the standard inhibitor, SPD304 (-5.6 kcal/mol), forming two hydrogen bonds with Y151 (2.76 Å) and S60 (2.83 Å), in addition to π-π interactions with Y59 (3.77 Å) and Y119 (4.47 Å) (Fig 2A and 2B, Table 4). Quercetin (- 5.6 kcal/mol) had the same binding energy as SPD304, and like rosmarinic acid, was located in the dimer interface of TNF-α. It formed three π-π interactions with Y59 (4.14 and 5.28 Å) and Y119 (5.33 Å) (Fig 2C and 2D, Table 4). Unlike either of these two compounds, SPD304 (-5.6 kcal/mol) had no hydrogen bonding interactions with TNF-α. The only interactions it made with the protein were hydrophobic in nature, and involved residues in the same region of the protein as rosmarinic acid and quercetin. Some of these interactions were π-sigma with G121 (3.64 Å) and Y119 (3.98 Å), π-π stacked and T-shaped with Y59 (4.76 Å) and Y119 (5.69 Å), π-alkyl with Y59 (3.91 Å), and amide-π stacked with L120 and G121 (3.81 and 4.29 Å, respectively) (Fig 2E and 2F, Table 4).

### ADME and toxicity analysis

The top-performing phytoconstituents from the molecular docking analysis—rosmarinic acid and quercetin—were evaluated using SwissADME to predict their physicochemical, pharmacokinetic, and drug-likeness profiles (Table 5; Fig 3). Both compounds have molecular weights less than 500 g/mol (rosmarinic acid 360.31 g/mol, quercetin 302.24 g/mol) and each have 5 hydrogen bond donors and, respectively, 8 and 7 hydrogen bond acceptors. Quercetin is much more rigid than rosmarinic acid, having 1 as opposed to 7 rotatable bonds. Their topological polar surface areas (TPSA) are 144.52 and 131.36 Å². Based on these predictions, both compounds would be considered water soluble (ESOL predicted Log S values of -3.44 and -3.19, respectively). From a lipophilicity standpoint, their predicted Log P values are 1.56 and 0.95. Of the two compounds, quercetin is predicted to be well absorbed from the gastrointestinal (GI) tract, while absorption of rosmarinic acid is predicted to be poor, most likely due to its high TPSA (>140 Å²). Neither compound is predicted to cross the blood brain barrier or be a substrate for P-glycoprotein (P-gp). Therefore, it is unlikely either would be subject to efflux by P-gp and cause adverse effects in the central nervous system.

**Fig 3.**
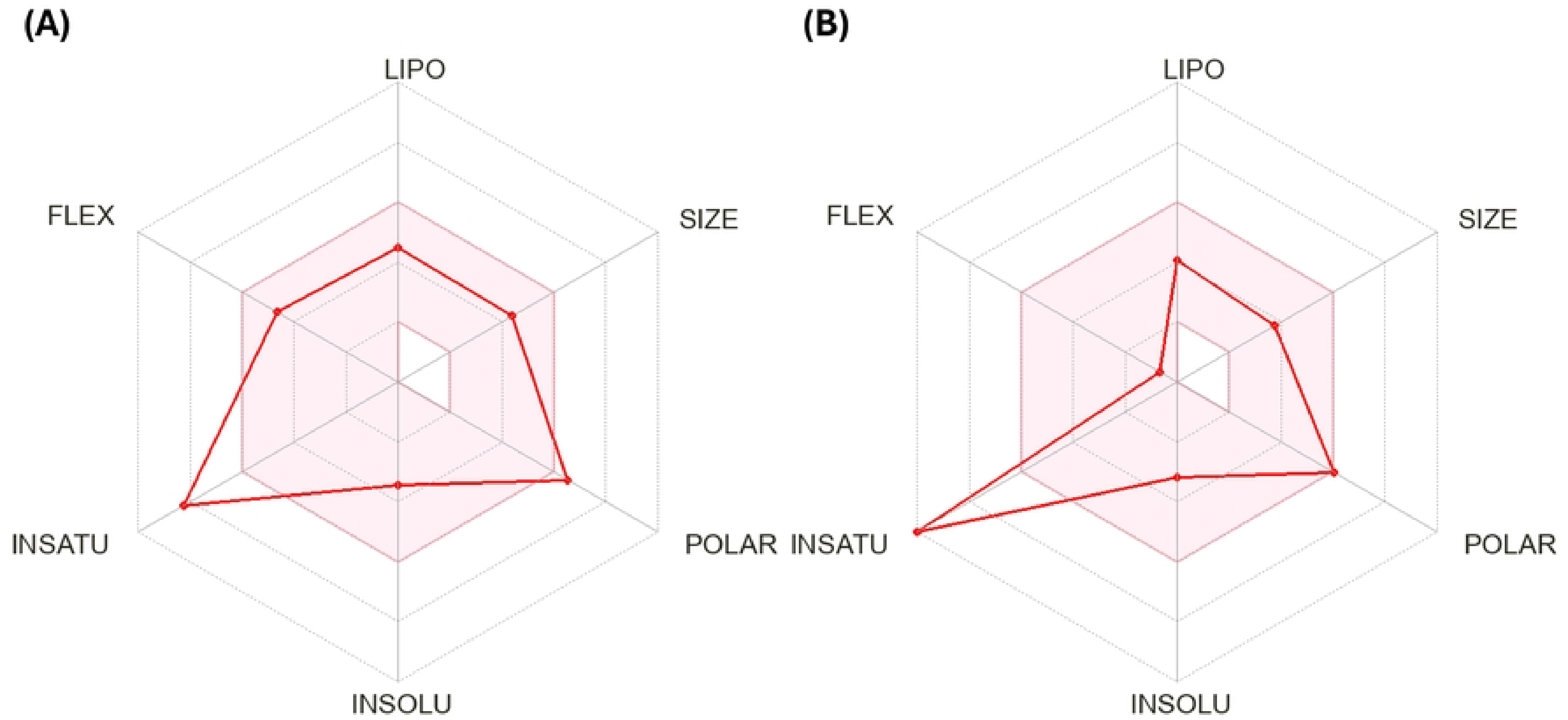
SwissADME oral bioavailability radar plots of (A) rosmarinic acid and (B) quercetin. The pink shaded zone represents the optimal physicochemical space for oral bioavailability across six descriptors: lipophilicity (LIPO), molecular size (SIZE), polarity (POLAR), aqueous insolubility (INSOLU), insaturation (INSATU), and conformational flexibility (FLEX).

**Table 5.**
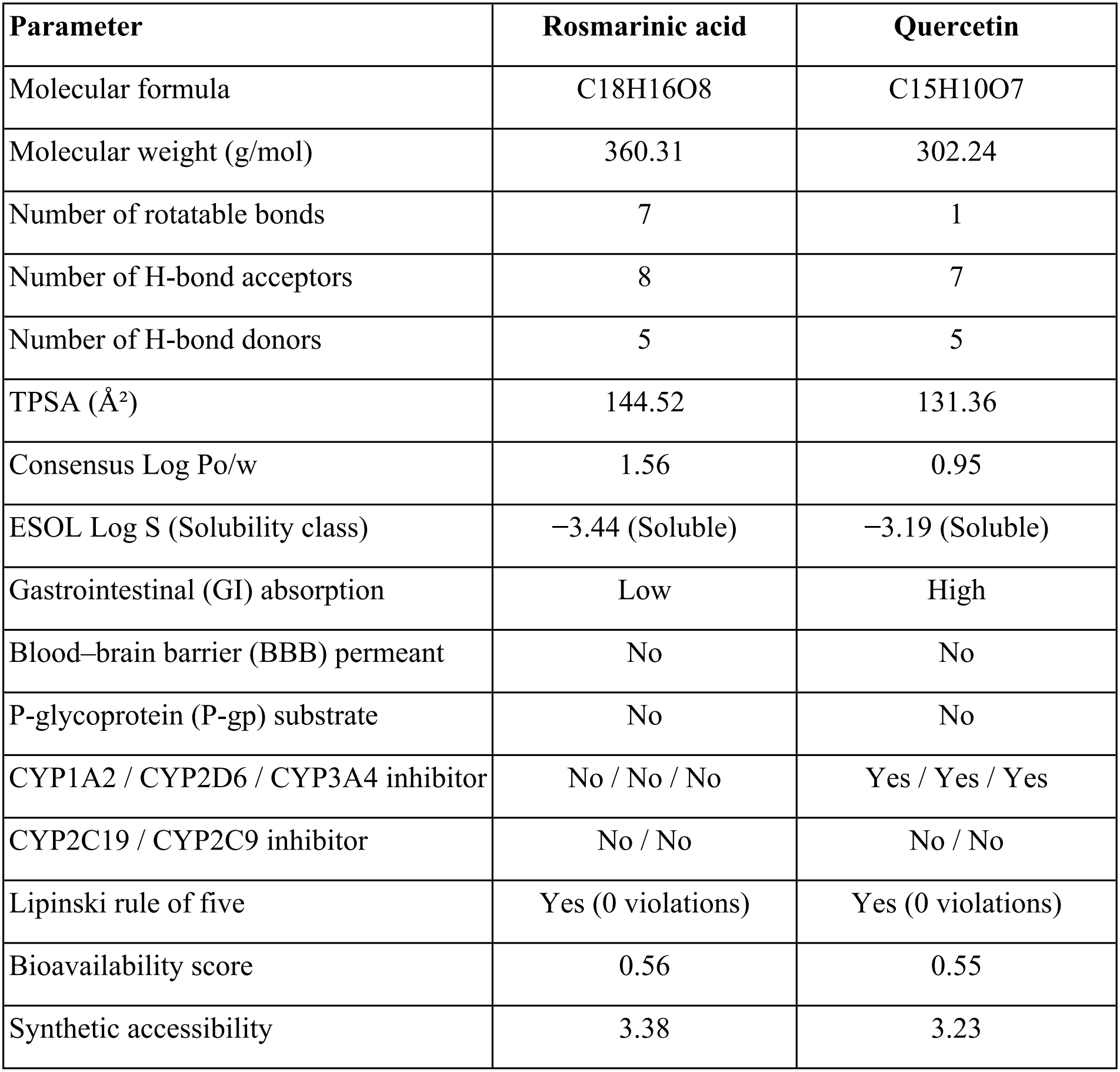
Key *in silico* physicochemical, pharmacokinetic, and drug-likeness parameters of rosmarinic acid and quercetin predicted by SwissADME.

| **Parameter** | **Rosmarinic acid** | **Quercetin** |
|---|---|---|
| Molecular formula | C18H16O8 | C15H10O7 |
| Molecular weight (g/mol) | 360.31 | 302.24 |
| Number of rotatable bonds | 7 | 1 |
| Number of H-bond acceptors | 8 | 7 |
| Number of H-bond donors | 5 | 5 |
| TPSA (Å<sup>2</sup>) | 144.52 | 131.36 |
| Consensus Log Po/w | 1.56 | 0.95 |
| ESOL Log S (Solubility class) | −3.44 (Soluble) | −3.19 (Soluble) |
| Gastrointestinal (GI) absorption | Low | High |
| Blood–brain barrier (BBB) permeant | No | No |
| P-glycoprotein (P-gp) substrate | No | No |
| CYP1A2 / CYP2D6 / CYP3A4 inhibitor | No / No / No | Yes / Yes / Yes |
| CYP2C19 / CYP2C9 inhibitor | No / No | No / No |
| Lipinski rule of five | Yes (0 violations) | Yes (0 violations) |
| Bioavailability score | 0.56 | 0.55 |
| Synthetic accessibility | 3.38 | 3.23 |

Rosmarinic acid had no inhibitory effect on any of the five isozymes tested (CYP1A2, CYP2C19, CYP2C9, CYP2D6, and CYP3A4). Therefore, it is unlikely to interact with other drugs metabolized by these enzymes. Quercetin inhibited CYP1A2, CYP2D6, and CYP3A4, but not CYP2C19 or CYP2C9. Neither compound violated any of Lipinski’s ‘Rule of 5’. Their Abbott bioavailability scores were 0.56 and 0.55 for rosmarinic acid and quercetin, respectively, and their synthetic accessibility scores were 3.38 and 3.23. From the SwissADME bioavailabilty radars (Fig 3A and 3B), of the 6 physiochemical properties considered, 5 (lipophilicity, size, polarity, insolubility and flexibility) of the compounds fall within the desired range to optimize a drug’s oral bioavailability. The 6th property, degree of unsaturation, is slightly outside the ideal range due to the presence of the compounds’ conjugated aromatic rings.

### *In* silico toxicity prediction

Using ProTox 3.0, 16 different toxicities were predicted for rosmarinic acid and quercetin (Fig 4). Overall, rosmarinic acid had the more favorable prediction, being inactive for 11 of the 16 toxicities assessed (Fig 4A). Of the 5 toxicities rosmarinic acid was predicted to be active against, the probabilities ranged from 0.46 to 0.54 for respiratory toxicity, and 0.65 to 0.85 for the other 4: mutagenicity, carcinogenicity and nutritional toxicity. Rosmarinic acid was also predicted to be inactive (probabilities ranging from 0.67 to 0.82) with respect to the 4 Tox21 signaling and stress response pathways: aryl hydrocarbon receptor, estrogen receptor alpha and ligand binding domain, and mitochondrial membrane potential. Of the 3 cytochrome P450s assessed, rosmarinic acid was predicted to be inactive against CYP1A2 (0.81), CYP2C19 (0.92), and CYP2E1 (1.00). Of the five predictions made, the greatest likelihood was immunotoxicity (0.93). Predictions of nephrotoxicity, CYP2C9 inhibition, and toxicity to the central nervous system, had probabilities of 0.64, 0.62, and 0.62, respectively. Toxicity to the whole organism was predicted to have a probability of 0.59 (Fig 4A). Quercetin was predicted to be active on 13 of the 16 toxicity end points examined (Fig 4B). Immunotoxicity (0.87), toxicity to the whole organism (0.53), and induction of CYP2E1 activity (1.00), were the only end points quercetin was not predicted to be active on. Most of the high probability predictions for quercetin activity were on targets involved in various aspects of cell signaling and metabolism. Quercetin was predicted to increase activity of CYP1A2 and CYP2C19, and bind to and activate the estrogen and aryl hydrocarbon receptors, with probabilities of 1.00, 0.99, 0.95, 0.91, and 0.87, respectively. Other end points with high probabilities of being adversely affected by quercetin include disruption of the mitochondrial membrane (1.00) and toxicity to the respiratory system (0.83). Moderate probabilities quercetin would be carcinogenic, nutritionally toxic, and nephrotoxic, were 0.68, 0.63, and 0.62, respectively. Probabilities of 0.53 and 0.51 were assigned to quercetin’s ability to cross the blood-brain barrier, and be mutagenic, respectively (Fig 4B).

**Figure 4.**
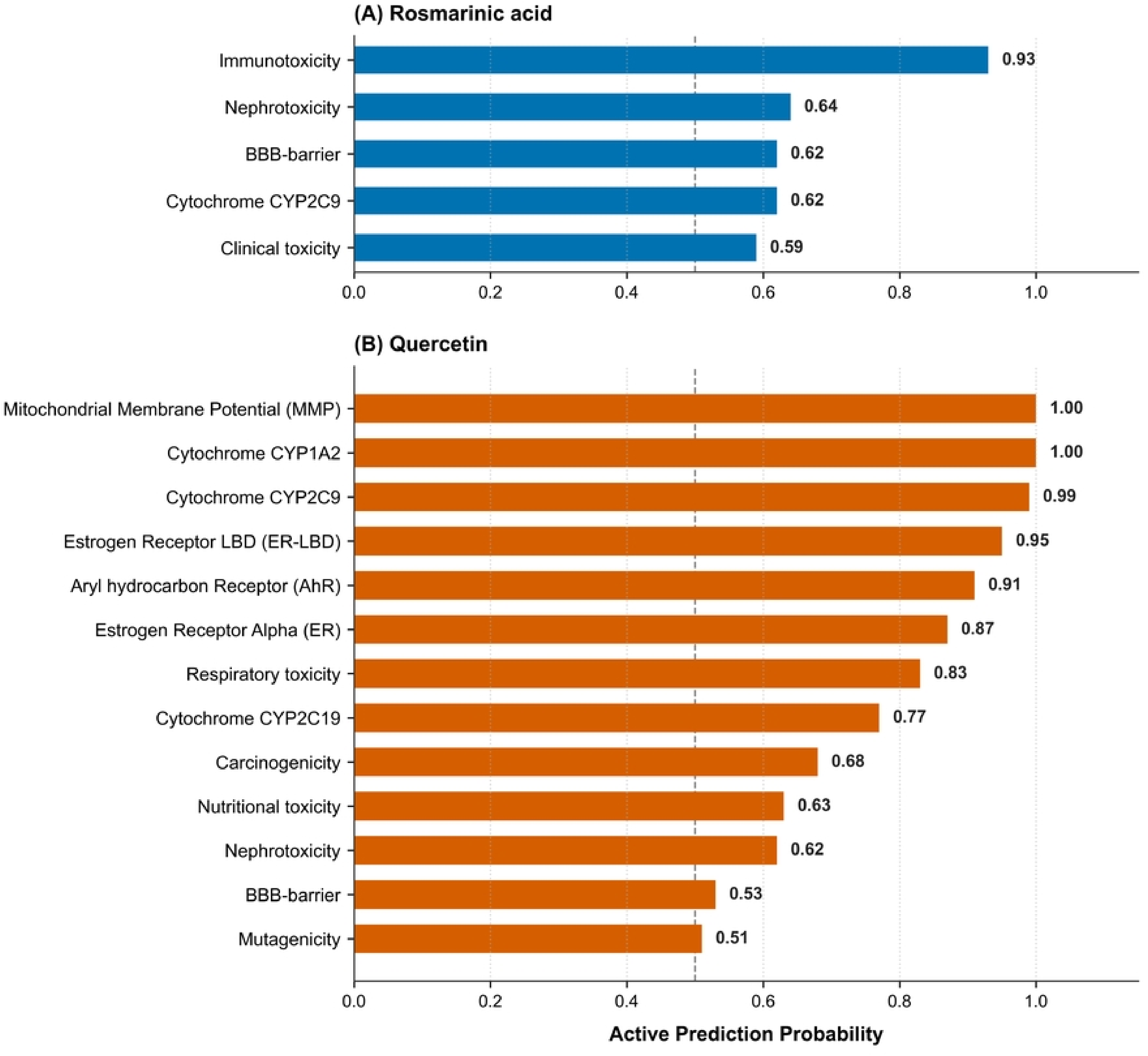
ProTox 3.0 *in silico* toxicity profiles illustrating the active prediction probabilities across organ toxicity, toxicological endpoints, Tox21 signaling/stress pathways, and cytochrome P450 metabolism targets for (A) rosmarinic acid and (B) quercetin. The vertical dashed line at 0.50 indicates the activity probability threshold.

## Discussion

This investigation examined various properties of an ethanol extract of *Praxelis clematidea* to assess its antioxidant, anti-inflammatory, and analgesic activities. Limited information is available to validate the use of this plant in traditional medicine to treat these conditions. In this study, some of the compounds present in the extract were identified and quantified using HPLC with diode array detection. Extracts were also subjected to various bioassays to assess their biological activity. Based on the results of these experiments, along with in silico predictions, plausible mechanisms to explain some of the observed effects were proposed.

Of the compounds identified and quantified by HPLC-DAD, phenolic acids and flavonols were the most abundant in the ethanolic extract of *P. clematidea*, totaling 151.15 mg/100 g. Trans-ferulic acid was the most plentiful at 77.35 ± 1.06 mg/100 g, followed by quercetin (35.27 ± 0.77 mg/100 g), kaempferol (32.52 ± 0.27 mg/100 g), and rosmarinic acid (6.01 ± 0.15 mg/100 g). Other members of the tribe Eupatorieae of the family Asteraceae also contain these and related compounds in varying amounts [23,24]. From a chemotaxonomic standpoint, it is of interest that some of these same compounds also possess biological activity. Two of the compounds identified in this extract, trans-ferulic and rosmarinic acids, are hydroxycinnamic acids, while the other two, quercetin and kaempferol, are flavonols. Compounds in these two classes have been shown to inhibit and scavenge various reactive oxygen species, and to interfere with pro-inflammatory signaling pathways [17–20].

Oxidative stress results in tissue damage and inflammation when the production of free radicals exceeds the body’s ability to remove them with antioxidants such as glutathione reductase, superoxide dismutase, and catalase [2–4]. *P. clematidea* has very high levels of several compounds with potent antioxidant activity, including trans-ferulic acid, quercetin, kaempferol, and rosmarinic acid. Polyphenols containing catechol groups, like quercetin and rosmarinic acid, and those with methoxy groups on adjacent carbons, like trans-ferulic acid, can effectively donate a hydrogen atom to stabilize a free radical [17,41]. Rosmarinic acid bound to human glutathione reductase (PDB: 1XAN) with a free energy of -6.1 kcal/mol, very similar to the inhibitor co-crystallized with the enzyme (-6.2 kcal/mol). In both cases, the inhibitor interacted with the same triplet of aromatic amino acids (Phe78, His82, and Phe87) of the enzyme via π-π interactions. Thus, components of *P. clematidea* may also inhibit some enzymes involved in regulating a cell’s redox state.

Excessive ROS activate various redox-sensitive transcription factors, including NF-κB, which promote expression of pro-inflammatory cytokines, including TNF-α, and increase expression of cyclooxygenase-2 (COX-2), leading to increased production of hyperalgesic prostaglandins [5–7]. Inhibition of these processes would account for some of the anti-inflammatory and analgesic effects of the extract of *P. clematidea*. Of the four polyphenols quantified in this extract, trans-ferulic acid, quercetin, kaempferol, and rosmarinic acid have been shown to reduce edema induced by carrageenan and xylene, decrease production of pro-inflammatory cytokines, and reduce both neurogenic and inflammatory pain [18,19,42,43]. Results of molecular docking experiments showed quercetin (-9.7 kcal/mol), kaempferol (-9.5 kcal/mol), and rosmarinic acid (-9.0 kcal/mol) bound to the active site of COX-2 (PDB: 3LN1) with affinities not much lower than that of the selective COX-2 inhibitor celecoxib (-12.1 kcal/mol). Rosmarinic acid and quercetin had binding energies of -6.2 and -5.6 kcal/mol, respectively, to TNF-α, and were thus equal to or better than the small molecule inhibitor SPD304 at -5.6 kcal/mol (PDB: 2AZ5). Rosmarinic acid formed conventional hydrogen bonds with Tyr151 and Ser60 of TNF-α, and stacked between the side chains of Tyr59 and Tyr119. Inhibition of trimerization of TNF-α requires interaction with these residues [44]. Of the compounds tested, rosmarinic acid, quercetin, and kaempferol had the highest binding energies to the μ (-8.1 to - 8.2 kcal/mol), δ (-7.9 to -8.2 kcal/mol), and CB2 (-8.4 to -8.6 kcal/mol) receptors. Thus, it is possible some of the antinociceptive effect of the extract is mediated through these receptors [9,10].

Potential leads identified by docking were subjected to in silico ADME and toxicity prediction. Of the two hits, rosmarinic acid and quercetin, neither violated more than one of Lipinski’s rules and both had relatively high (0.56 and 0.55, respectively) bioavailability scores, suggesting they may be orally bioavailable [29]. Of the two, quercetin had the higher predicted gut absorption. Rosmarinic acid has a large polar surface area (144.52 Å²) and, as a result, low permeability through cell membranes. Compounds with this property are often poorly absorbed from the gut and may be broken down by the gut microflora to more absorbable metabolites [45]. Neither compound was predicted to cross the blood-brain barrier or be a substrate for P-glycoprotein, and therefore, are unlikely to produce the central nervous system side effects often seen with centrally acting analgesics [46]. Of the five major cytochrome P450 enzymes, quercetin was predicted to inhibit CYP1A2, 2D6, and 3A4, in agreement with other reports [47]. Rosmarinic acid was not predicted to inhibit any of these enzymes. Overall, rosmarinic acid was predicted to be safer than quercetin, based on the lower number of toxic effects (11 of 16) predicted by ProTox 3.0. Many of the toxicities predicted for quercetin were related to activation of stress response and nuclear receptor pathways, and are thought to be false positives associated with polyphenols containing catechol groups (PAINS) [48].

There are some limitations to this study that should be noted. Of the many constituents present in the extract, only four polyphenols were quantified by HPLC-DAD. Other techniques, such as LC-MS/MS, should be used to identify additional non-phenolic constituents, including sesquiterpene lactones and triterpenoids, which may also be present in Asteraceae and contribute to the activity of the extract. Based on the information obtained from molecular docking and ADMET predictions, it is premature to conclude any mechanism of action of the extract *in vivo*. More in-depth studies are required, including molecular dynamics simulations and *in vitro* assays to determine if and how the extract interacts with and inhibits various enzymes, including COX-2 and TNF-α. Reversal of any observed effects with appropriate antagonists would also be informative. Prior to testing in humans, toxicology studies to assess the safety of the extract should be conducted.

## Conclusion

The present study provides the first integrated phytochemical, biological, and *in silico* characterization of the ethanolic extract of *Praxelis clematidea*, substantiating its traditional medicinal use in managing oxidative stress, inflammation, and pain. Quantitative HPLC-DAD analysis established that the extract is rich in bioactive polyphenols, notably *trans*-ferulic acid, quercetin, kaempferol, and rosmarinic acid. It is likely these and other constituents in the extract are responsible for its antioxidant, anti-inflammatory, and antinociceptive activity. Using molecular docking, it was shown rosmarinic and quercetin bind with high affinity and form numerous favorable interactions with some of the same molecular targets affected by oxidation, inflammation, and pain. Binding of these two compounds to human glutathione reductase, TNF-α, COX-2, as well as opioid and cannabinoid (CB2) receptors, was comparable to or better than standard ligands. From a drug development standpoint, rosmarinic acid has the most favorable overall in silico properties, including low toxicity and good oral bioavailability. Future investigations incorporating untargeted metabolomic profiling, molecular dynamics simulations, targeted *in vitro* enzymatic assays, and sub-chronic *in vivo* safety evaluations will be essential to advance these bioactive constituents toward standardized phytopharmaceutical development.

## Acknowledgements

The authors are thankful to Professor Dr. K M Khairul Alam, Department of Pharmacy, Jahangirnagar University, Savar, Dhaka, Bangladesh, for his keen supervision and providing the facilities to conduct the research successfully.

## CRediT authorship contribution statement

**Tanbin Jahan Ferdousy**: Conceptualization, Data curation, Investigation, Project administration, Resources, Software, Validation, Visualization, Writing – original draft preparation, Writing – review & editing

**Md Mehedy Hasan Miraz**: Conceptualization, Data Curation, Formal analysis, Methodology, Resources, Software, Visualization, Writing – original draft preparation

**Mohammad Abbas Gani**: Formal analysis, Methodology, Resources, Validation, Writing – review & editing

**Mohammad Salahuddin Bhuiya**: Formal analysis, Investigation, Resources, Validation, Writing – review & editing

**K M Khairul Alam**: Conceptualization, Data curation, Project administration, Investigation, Supervision, Methodology, Writing – original draft preparation, Writing – review & editing

